# Prosaposin differentially modulates lipid metabolism of striatal and non-striatal D1R-expressing neurons and regulates L-DOPA responses and dyskinesia

**DOI:** 10.64898/2026.12.02.770959

**Authors:** Yachao He, Ibrahim Kaya, Yunting Yang, Anna Nilsson, Reza Shariatgorji, Ioannis Mantas, Xiaoqun Zhang, Per E Andren, Per Svenningsson

## Abstract

Parkinson’s disease (PD) is the second most common neurodegenerative disorder. L-3,4-dihydroxyphenylalanine (L-DOPA) remains the most effective therapy for PD. However, chronic administration of L-DOPA is accompanied by the emergence of abnormal involuntary movements, L-DOPA-induced dyskinesia (LID), which remains difficult to treat. The overstimulation of D1 receptors in striatal medium spiny neurons induces widespread molecular adaptations in the dopamine-denervated striatum. Emerging evidence suggests that lipid metabolism is dysregulated in experimental LID rats, non-human primates, and patients. Further, chronic L-DOPA treatment induces oxidative stress, which increases neuronal vulnerability. Prosaposin (PSAP) modulates oxidative stress in neurons and regulates the metabolism of both glycerophospholipids and sphingolipids. To study PSAP’s role in LID, we measured PSAP levels in the striatum of a unilateral 6-OHDA-based LID model and found PSAP levels were upregulated in the denervated striatum. To further understand the molecular mechanism, we conditionally deleted PSAP in dopamine D1 receptor (D1R)-expressing neurons in mice (cPSAP^D1^) and characterized the striatal and non-striatal molecular and functional changes in these mice. cPSAP^D1^ mice displayed changes in non-striatal regions in levels of cell markers and related function, along with lipofuscin accumulation mainly composed of sphingolipids and glycerophospholipids and reduced sulfatides. By contrast, cPSAP^D1^ mice showed little change in levels of dopaminergic markers, striatal markers, neuropeptides, and neurotransmitters, responses to psychostimulants, and lipid metabolism in the striatum. cPSAP^D1^ mice lesioned with 6-OHDA are more sensitive to L-DOPA treatment and less susceptible to LID than WT mice, with reduced L-DOPA accumulation in the lesioned striatum. Furthermore, chronic L-DOPA treatment induced lipid changes in the lesioned striatum of WT but not cPSAP^D1^ mice. In conclusion, PSAP differentially modulates lipid metabolism of striatal and non-striatal D1R-expressing neurons and regulates L-DOPA responses and dyskinesia.

## INTRODUCTION

Parkinson’s disease (PD) is the second most common neurodegenerative disorder, pathologically characterized by dopaminergic neuronal loss in the substantia nigra. L-dihydroxyphenylalanine (L-DOPA), the precursor of dopamine (DA), remains the most effective therapy for PD^1^. However, chronic administration of L-DOPA is accompanied by the emergence of abnormal involuntary movements, L-DOPA-induced dyskinesia (LID), in 10% of patients per year of treatment, corresponding to about 40% of patients after 4–6 years of therapy^2^, and up to 80% of PD patients in general^1^. LID poses negative influences on the quality of life of patients, and the burden can be even larger than PD itself^3^. LID and motor fluctuations motivated pump-based L-DOPA therapies, which may reduce LID^4^. Except for dopaminergic management, amantadine, an NMDA receptor antagonist, and deep brain stimulation (DBS) surgery are some of the limited approaches for LID treatment^5^.

The mechanism of LID involves multiple neurotransmission systems, and the dopaminergic system is the most studied^3^. It is believed that a combination of dopaminergic denervation and dopamine replacement therapy causes inappropriate signaling between the motor cortex and the striatum^6^. The overstimulation of D1 receptors in striatal medium spiny neurons has been reported to induce widespread molecular adaptations in the dopamine-denervated striatum^1, 3, 7^. A metabolic profiling study in CSF and plasma from PD patients has shown that the glycosphingolipid metabolic pathway relates to LID and associates with the severity of dyskinetic movements^8^. Consistently, dysregulation in the sphingolipid signaling pathway and glycerophospholipid metabolism has been revealed in a rat model of PD with LID^9^. Moreover, we previously conducted spatial lipidomic analyses in a primate LID model and revealed an association between LID and depletion of antioxidant ether phosphatidylcholines in motor-related brain regions, along with elevations in polyunsaturated fatty acid-containing glycerophospholipids. We proposed a link between lipid metabolism, neurotransmission dysregulation, and LID^10^. However, the underlying mechanisms of the revealed lipid changes remain uninvestigated.

Prosaposin (PSAP) is a pleiotropic lysosomal protein and the precursor of saposins A-D^11^. Saposins are critical regulators of lipid metabolism, particularly sphingolipid metabolism^11^. PSAP mutations have been linked to PD^12^. Our previous work has demonstrated that dopaminergic neuronal PSAP deficiency causes widespread alterations of lipids, including sphingolipids and glycerophospholipids, on a whole-brain scale^13^. A genome-wide CRISPR interference and activation screen study identified PSAP as a key modulator of neuronal sensitization to oxidative stress^14^. Knockdown of PSAP in human iPSC-derived neurons leads to large-scale disruptions of lipid metabolism, including glycosphingolipids, ether lipids, and glycerophospholipids, which trigger neuronal ferroptosis upon oxidative stress^14^. In addition to its roles in lysosome function and lipid metabolism, PSAP participates in regulating mitochondrial function and longevity^15^. Importantly, chronic L-DOPA treatment induces free radical-mediated oxidative stress in the striatum that facilitates the development of hyperkinetic movements^16^. Consistently, various antioxidant compounds, including α-lipoic acid and resveratrol, show therapeutic effects in LID animal models^17, 18^. Therefore, an investigation of how PSAP levels are affected by oxidative stress in the striatum of LID models and whether it is associated with the revealed lipid alterations may help understand the mechanism of LID and offer a novel therapeutic target.

In this study, we first examined the levels of PSAP in 6-OHDA-induced hemiparkinsonian rats chronically treated with L-DOPA. We then conditionally deleted PSAP in dopamine D1 receptor (D1R)-expressing neurons in mice (cPSAP^D1^) and characterized the striatal and non-striatal molecular and functional features in these mice, including levels of dopaminergic markers, striatal markers, neuropeptides, and neurotransmitters, locomotor responses to the stimulation of cocaine and amphetamine, levels of claustrum markers, and glutamate release in the cortex. Additionally, we investigated the locomotor sensitization of 6-OHDA-lesioned cPSAP^D1^ mice to L-DOPA treatment and their susceptibility to LID. Moreover, as L-DOPA and its metabolite 3-O-methydopa (3-OMD) have been reported to be abnormally elevated in various brain regions of LID primates, we measured L-DOPA and 3-OMD in studied mouse brains. Finally, to understand the lipid role in LID and whether PSAP is involved in the pathogenesis, the matrix-assisted laser desorption/ionization-mass spectrometry imaging (MALDI-MSI) technique has been employed to profile the lipid landscape in untreated and LID mice of both genotypes.

## RESULTS

### Upregulation of striatal PSAP by L-DOPA treatment in hemiparkinsonian rats and genetic deletion of PSAP in striatal and non-striatal D1R-expressing neurons in mice

Chronic L-DOPA treatment induces oxidative stress in the striatum^16^. Lipid metabolism dysregulation, including glycerophospholipids and sphingolipid metabolism, features the complex striatal metabolic alterations in L-DOPA-induced dyskinesia (LID) in rats^9^. PSAP is a modulator of oxidative stress in neurons and plays a critical role in regulating the metabolism of both glycerophospholipids and sphingolipids^13, 14^. To investigate if PSAP is the culprit of lipid changes in LID, we performed *in situ* hybridization of PSAP in brain sections from 6-OHDA-induced hemi-parkinsonian rats chronically treated with L-DOPA (Fig. 1A). Surprisingly, it turned out that PSAP was upregulated in the dopamine-lesioned side of L-DOPA-treated rat brain sections, as compared to saline-treated controls (Fig. 1A, 1B).

**Figure 1.**
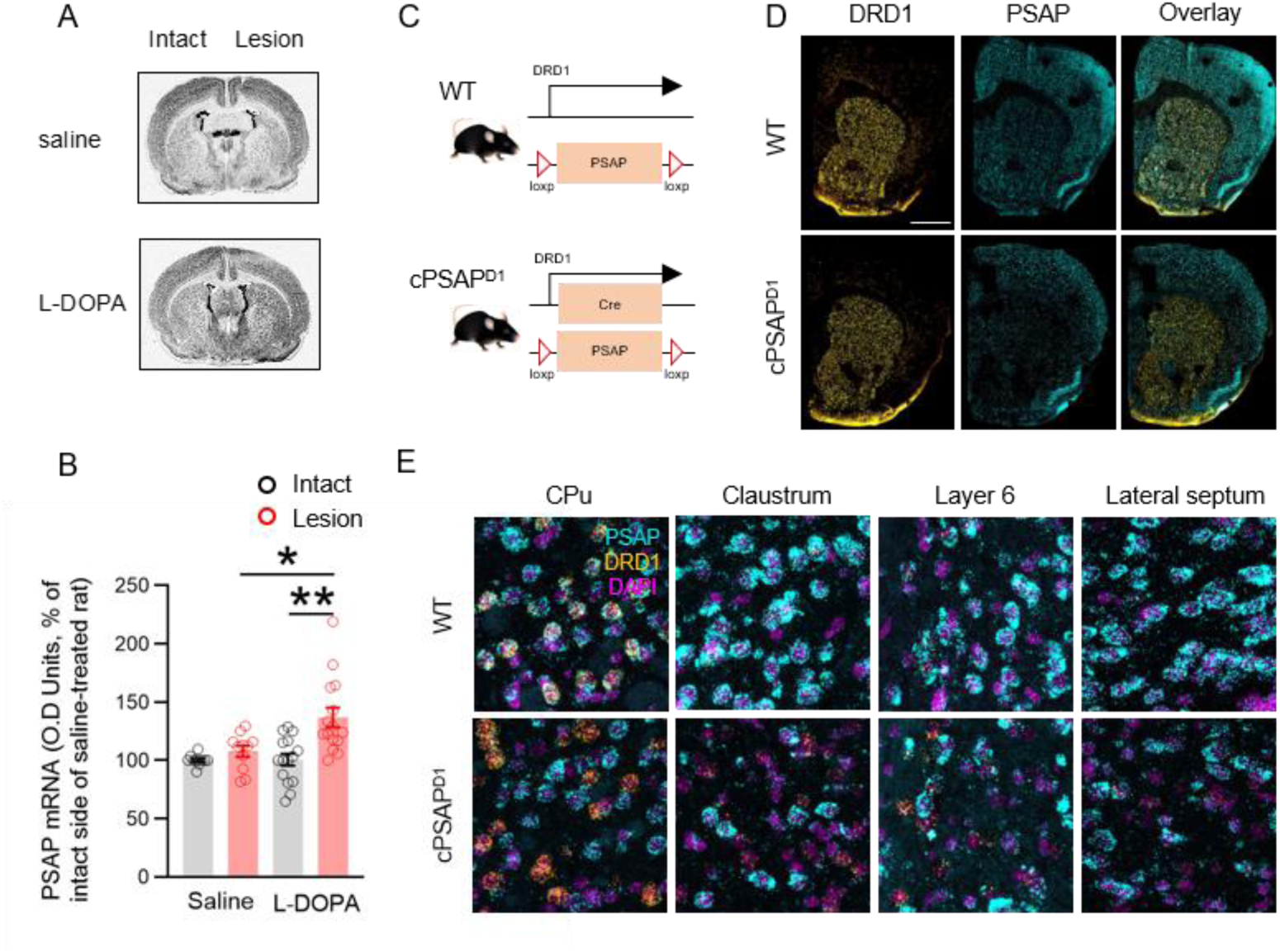
Upregulation of striatal PSAP by chronic L-DOPA treatment and genetic deletion of PSAP in dopamine D1 receptor-expressing neurons. **(A)** Representative in situ hybridization (ISH) autoradiographs of PSAP levels in 6-OHDA-lesioned saline/L-DOPA treated rat brain sections. **(B)** Bar graph showing quantification of optical density (O.D.) values of PSAP mRNA levels in intact and lesioned sides of saline- or L-DOPA-treated rat brain sections; N (saline, L-DOPA) =11, 15; One-way ANOVA with Bonferroni’s *post hoc* test. **(C)** Illustration showing conditional knockout strategy of PSAP in mice. **(D)** Representative fluorescent ISH images of D1R and PSAP at the striatal level of WT and cPSAP^D1^ mouse brains. **(E)** High-magnification fluorescent ISH images of D1R and PSAP in substructures of the striatal section, including caudate-putamen (CPu), claustrum, layer 6, and lateral septum.

Abnormalities in dopamine D1 receptor (D1R)-expressing neurons have long been linked to the development of LID^3^. To understand the role of PSAP in LID, we developed a conditional mouse model (cPSAP^D1^) and deleted PSAP in D1R-expressing neurons (Fig. 1C). Fluorescent *in situ* hybridization (FISH) demonstrated that PSAP was genetically deleted specifically in D1R-expressing regions (Fig. 1D). In detail, PSAP deletion was observed in the striatum, i.e. caudate-putamen (CPu), and also D1R-expressing non-striatal regions, including the claustrum, layer 6, and lateral septum (Fig. 1E).

### cPSAP^D1^ mice show unaltered levels of striatal markers, neuropeptides, and responses to psychostimulants, but mildly increased dopamine-related neurotransmitters

To systematically characterize the cPSAP^D1^ mouse line, we first examined the levels of basic striatal markers, including D1R, dopamine- and cAMP-regulated neuronal phosphoprotein-32 (DARPP32), and tyrosine hydroxylase (TH). Immunofluorescent staining showed no difference in D1R, DARPP32, or TH levels between wild-type (WT) and cPSAP^D1^ mice (Fig. 2A, 2B). We also investigated the striatal neuropeptide levels, including prodynorphin (PDYN) and proenkephalin (PENK), generated by D1R and DRD2 neurons, respectively. However, both neuropeptides showed no difference in cPSAP^D1^ mice, compared to WT controls (Fig. 2C, 2D). Since neuropeptides can be further processed to other smaller fragments, we applied a more powerful method, MALDI-MSI, to map neuropeptides in the striatal sections. Consistently, all PDYN-derived neuropeptides, including DynA (2-8), DynA (10-17), α-neo (2-10), and β-neo-endorphin, were unaltered in the striatum of cPSAP^D1^ mice (Fig. 2E, 2F). Likewise, all PENK-derived neuropeptides, substance P (Sub-P), PEP19, and somatostatin-14 remained unaltered. Furthermore, we also performed MALDI-MSI to investigate the neurotransmitter and related metabolite profile in these mice. Although D1R-expressing neurons are GABAergic, GABA levels did not change in cPSAP^D1^ mice (Fig. 2G-I). However, dopamine (DA), 3-methoxytyramine (3-MT), and tyramine were slightly but significantly increased in the striatum and cortex of cPSAP^D1^ mice (Fig. 2G-I). Other neurotransmitters and metabolites, including homovanillic acid (HVA), DOPAL, DOPAC, creatinine, taurine, spermidine, histidine, 5-hydroxytryptamine (5-HT), 5-hydroxy indoleacetic acid (5-HIAA), norepinephrine (NE), and tocopherol, were not changed (Fig. 2G-I).

**Figure 2.**
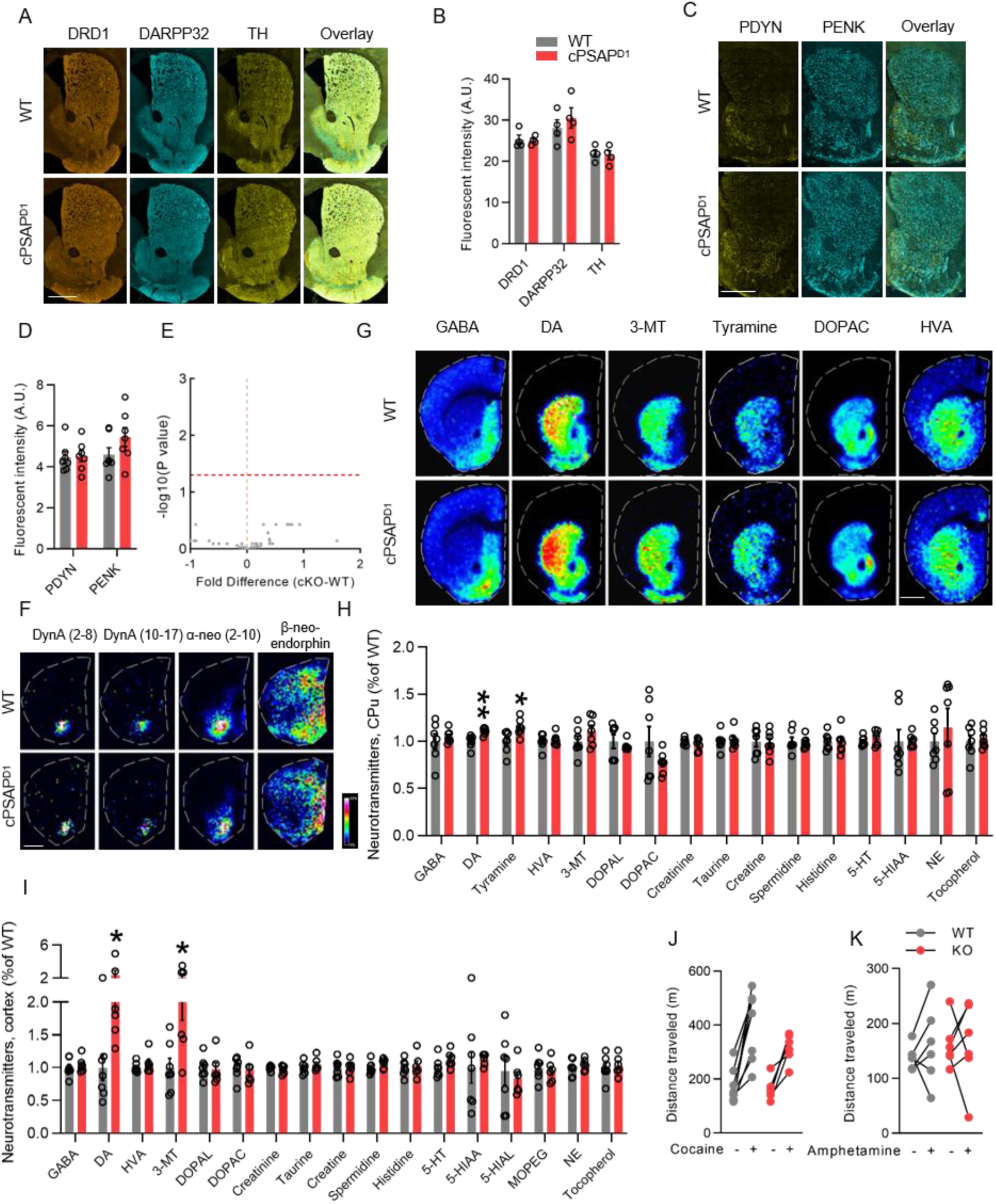
cPSAP^D1^ mice show unaltered levels of striatal markers, neuropeptides, and responses to psychostimulants, but mildly increased dopamine-related neurotransmitters. **(A-B)** Representative immunofluorescent images (A) and fluorescent intensity quantifications (B) of D1R, DARPP32, and TH in the striatum of WT and cPSAP^D1^ mice. **(C-D)** Representative fluorescent ISH images (C) and fluorescent intensity quantifications (D) of prodynorphin (PDYN) and proenkephalin (PENK) in the striatum of WT and cPSAP^D1^ mice. **(E-F)** Volcano plot (E) and representative ion images (F) of neuropeptides detected by MALDI-FTICR-MSI in the striatum of WT and cPSAP^D1^ mice. (**G-I**) Representative ion images (G) and quantifications of neurotransmitters detected by MALDI-MSI in the CPu (H) and cortex (I) in the striatum of WT and cPSAP^D1^ mice. (**J-K**) Distance traveled by WT and cPSAP^D1^ mice treated with cocaine or saline (J) and amphetamine or saline (K) in the open field test. Data are presented as mean ± S.E.M. N (WT, cPSAP^D1^) = 4, 4 in (B), 7, 7 in (D, E, H, I), 8, 6 in (J), and 6, 6 in (K). Student’s *t*-test for (B, D, H, I); RM two-way ANOVA for (J-K). \**p* ˂ 0.05. Scale bars, 1mm; MALDI-FTICR-MS ion images are shown using a rainbow scale (scaled to 100% of the maximum ion intensity) for visualization.

To test the D1R-expressing neuronal function, we treated cPSAP^D1^ mice with psychostimulants that increase the synaptic concentration of dopamine, including amphetamine and cocaine, and recorded the locomotion of the mice. cPSAP^D1^ mice did not show altered responsiveness to these two drugs either (Fig. 2J, 2K). Altogether, no major abnormalities have been unveiled in the cPSAP^D1^ mice in the striatum.

### cPSAP^D1^ mice display lipofuscin accumulation mainly composed of sphingolipids and glycerophospholipids in D1R-expressing non-striatal regions

PSAP is heavily involved in lipid metabolism, especially sphingolipid and glycerophospholipid metabolism. As lipid metabolism abnormalities usually result in the formation of autofluorescent lipofuscin, we imaged these mouse brain sections and found much stronger autofluorescence in the brain sections from cPSAP^D1^ mice compared to control mice, mimicking lipofuscin (Fig. 3A). Specifically, autofluorescence was observed in non-striatal D1R-expressing regions, including the layer 6 of cortex, claustrum, and lateral septum, but not in the CPu (Fig. 3A). To decipher the lipid components of these lipofuscin-like accumulations, we carried out spatial lipidomics with MALDI-Fourier-transform ion cyclotron resonance (FTICR)-MSI on these mouse brain sections. Untargeted analysis was performed and peak areas were quantified in the cortex (layer 1-5 versus 6), claustrum, CPu, and lateral septum (Fig. 3B). Consistent with autofluorescence findings, we found significant lipid changes mainly in the claustrum, layer 6, and lateral septum, but not layer 1-5 or CPu of the cPSAP^D1^ mouse brains (Fig. 3C-G). Specifically, BMP(42:10), BMP(44:12), GM2(36:1), GM3(36:1), PE(36:4), PE(38:6), PI(36:4), PS(34:1), PS(36:2), PS(40:6), and CerP(36:1) were elevated in the claustrum of cPSAP^D1^ mice compared to WT mice (Fig. 3C, H); meanwhile, sulfatides, including SHexCer(t38:1), SHexCer(d40:2), SHexCer(d41:2), SHexCer(d42:2), SHexCer(d44:2), SHexCer(t42:1), SHexCer(t42:2), and SHexCer(t44:2), and PS(40:4) were decreased in the claustrum of cPSAP^D1^ mice compared to WT mice (Fig. 3C, I). In layer 6 of cortex, BMP(44:12), GM2(36:1), and GM3(36:1) were significantly increased in cPSAP^D1^ mice (Fig. 3C, H). In the lateral septum, BMP(42:10), BMP(44:12), GM1(36:1), GM2(36:1), and PI (38:6) were significantly increased.

**Figure 3.**
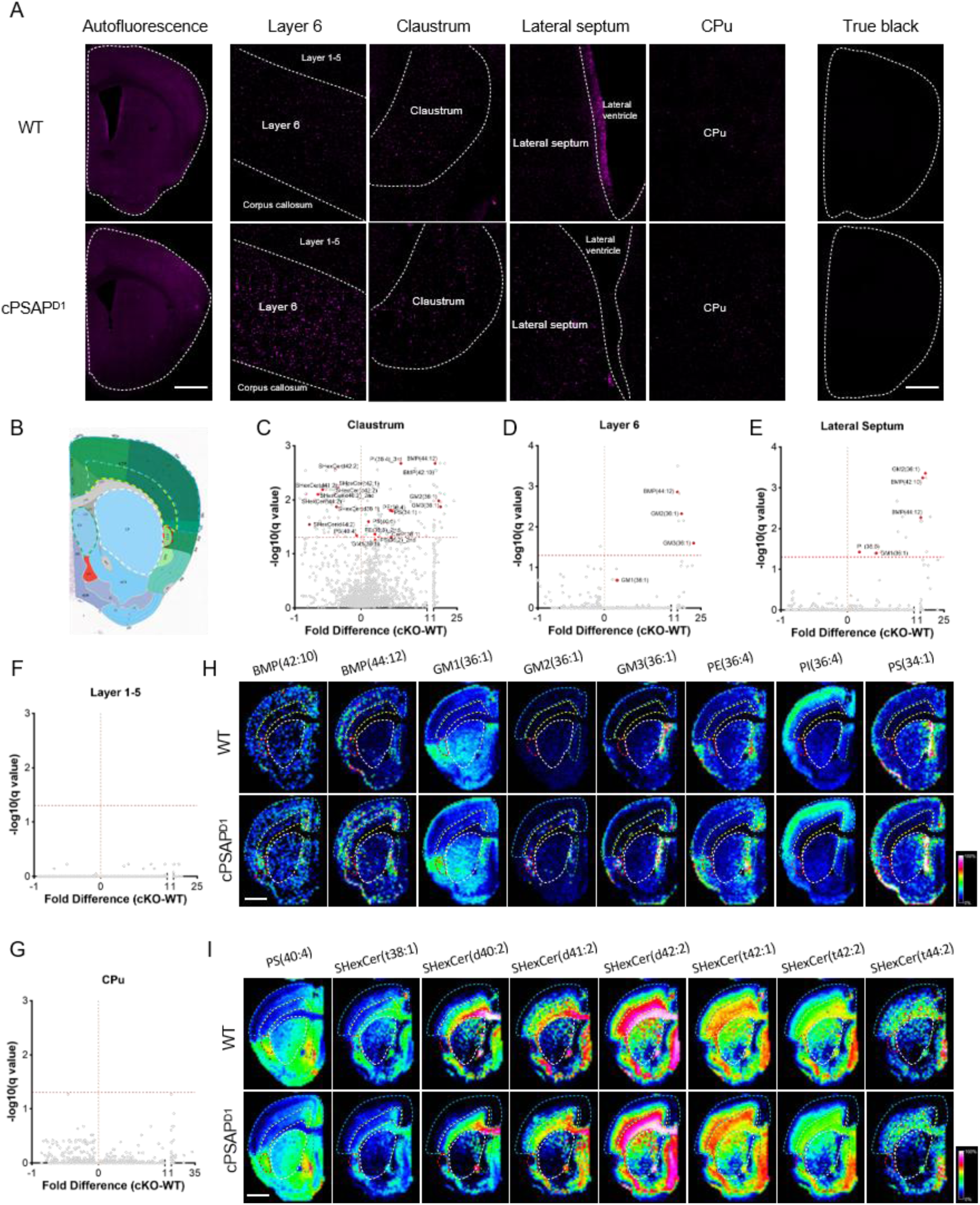
cPSAP^D1^ mice display non-striatal lipofuscin accumulation mainly composed of sphingolipids and glycerophospholipids in D1R-expressing regions. **(A)** Representative images of lipofuscin autofluorescence in the striatal sections of WT and cPSAP^D1^ mice with or without true black (lipofuscin quencher) treatment. Left column, low-magnification images of autofluorescence in brain sections; middle columns, high-magnification images of autofluorescence in layer 6, claustrum, lateral septum, and CPu; right column, images of autofluorescence in brain sections treated with true black. **(B)** Diagram (from the Allen Mouse Brain Atlas) with quantification regions for lipid contents in brain sections. Blue dashed line, layer 1-5; yellow dashed line, layer 6; red dashed line, claustrum; white dashed line, CPu; green dashed line, lateral septum. (**C-G**) Volcano plots showing peaks captured by MALDI-FTICR-MSI in the claustrum (C), layer 6 (D), lateral septum (E), layer 1-5 (F), and CPu (G) of WT and cPSAP^D1^ mice; the significantly changed peaks have been annotated manually, and specific lipids have been identified and labeled in red in the plots accordingly. (**H-I**) Representative ion images of lipids that increased in either of the brain regions, including BMP(42:10), BMP(44:12), GM1(36:1), GM2(36:1), GM3(36:1), PE(36:4), PI(36:4), PS(34:1), or lipids that decreased in the claustrum, including PS(40:4), SHexCer(t38:1), SHexCer(d40:2), SHexCer(d41:2), SHexCer(d42:2), SHexCer(t42:1), SHexCer(t42:2), and SHexCer(t44:2), of WT and cPSAP^D1^ mice. N (WT, cPSAP^D1^) = 7, 7. Scale bars, 1mm; MALDI-FTICR-MS ion images are shown using a rainbow scale (scaled to 100% of the maximum ion intensity) for visualization.

### cPSAP^D1^ mice show reduced Oprk-1 levels in the claustrum and decreased evoked glutamate release in the cortex

As the most severe lipid changes were found in the claustrum, we were intrigued to specifically check if there were changes in claustrum markers. G protein subunit beta 4 (Gnb4), netrin G2 (Ntng 2), opioid receptor kappa 1 (Oprk1), solute carrier family 17-member 6 (Scl17a6), and somatostatin receptor 2 (Sstr2) are claustrum-enriched genes^19–22^. We investigated the expression of these five genes by *in situ* hybridization and validated the claustrum-enriching pattern of these genes (Fig. 4A). Interestingly, we detected significantly lower levels of Oprk1 in the claustrum of cPSAP^D1^ mice (Fig. 4B). However, levels of Gnb4, Ntng2, Scl17a6, and Sstr2 in the claustrum did not vary between WT and cPSAP^D1^ mice (Fig. 4B).

**Figure 4.**
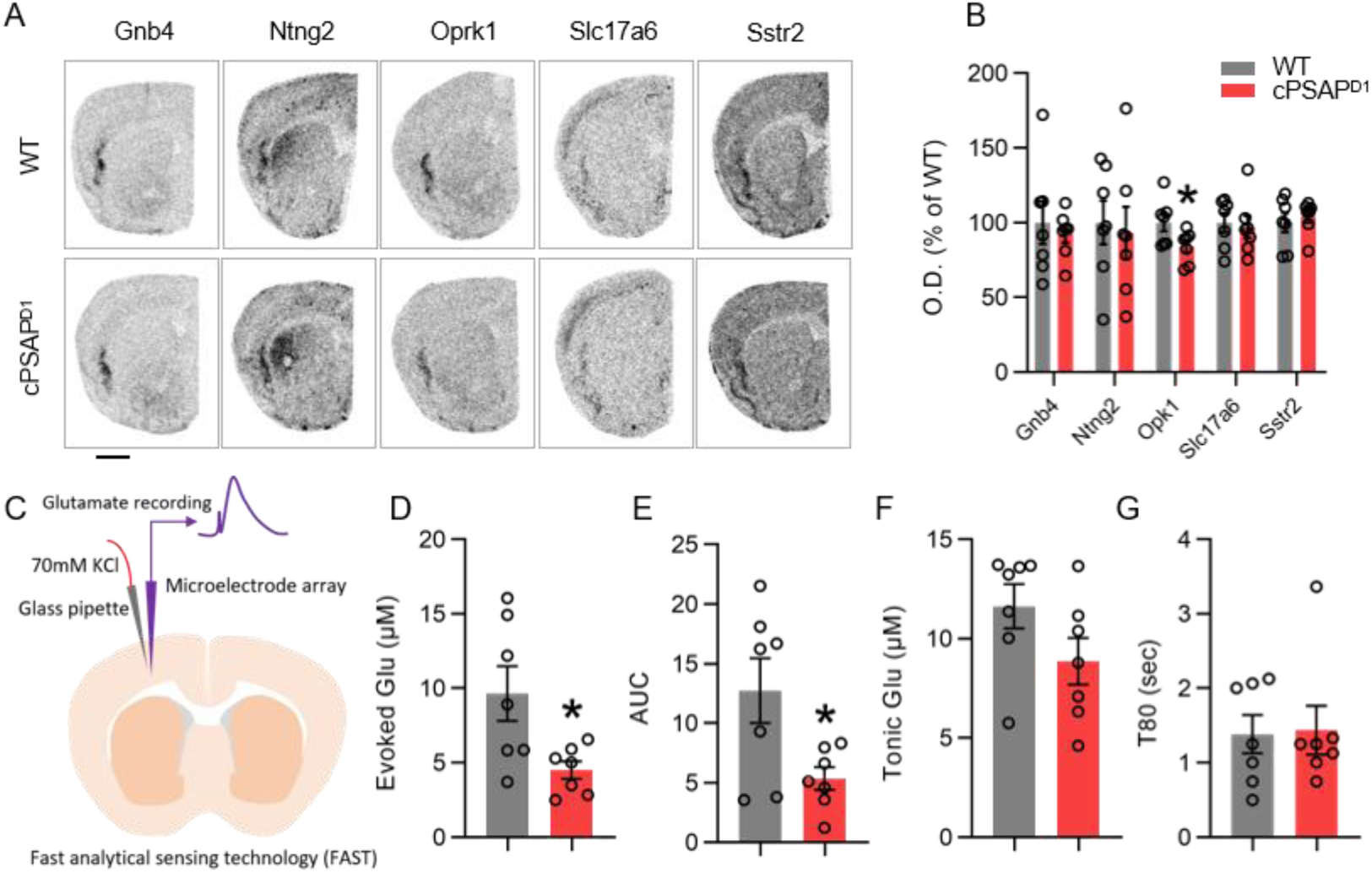
cPSAP^D1^ mice display decreased Oprk1 in the claustrum and reduced evoked glutamate release in the cortex. (**A-B**) Representative ISH autoradiographs (A) and optical density (O.D.) quantifications (B) of mRNA for G protein subunit beta 4 (Gnb4), netrin G2 (Ntng 2), and opioid receptor kappa 1 (Oprk1), solute carrier family 17 member 6 (Scl17a6), and somatostatin receptor 2 (Sstr2) in the claustrum of WT and cPSAP^D1^ mice. (C) Schematic representation of Fast analytical sensing technology (FAST) glutamate recording. (**D–G**) Bar graphs (WT: n = 7, cPSAP^D1^: n = 7) showing the evoked glutamate release concentration (D), the area under the curve (AUC) of the glutamate wave (E), the tonic glutamate release concentration (F), and the T80 (G). Data are presented as mean ± S.E.M. N (WT, cPSAP^D1^) = 7, 7. Student’s *t*-test. \**p* ˂ 0.05. Scale bar, 1mm.

Another non-striatal region that shows obvious lipid accumulation is layer 6 of the cortex. Since D1R neurons in the cortex are glutamatergic, we examined glutamate release in the cortex of these mice by Fast Analytical Sensing Technology (FAST) glutamate recording (Fig. 4C). We measured the amplitude of tonic and evoked release in the deep layer cortex of WT and cPSAP^D1^ mice. Interestingly, the evoked release and AUC of glutamate levels were significantly decreased in cPSAP^D1^ mice compared to WT (Fig. 4D, E). However, we observed no changes in tonic release in cPSAP^D1^ mice (Fig. 4F). Likewise, the T80, an indicator of glutamate clearance, was unaltered in cPSAP^D1^ mice, which means the decreased AUC mainly derived from the low wave peak amplitude (Fig. 4G).

### cPSAP^D1^ mice show increased locomotor sensitization to L-DOPA and are less vulnerable to LID, accompanied by reduced L-DOPA accumulation in the lesioned striatum

As we have observed increased PSAP levels in the striatum of the LID model (Fig 1), we wanted to initiate studies on the role of PSAP in mediating LID. To examine if cPSAP^D1^ mice have different responsivity to LID, we performed a 6-OHDA lesion in WT and cPSAP^D1^ mice and exposed them to chronic treatment of L-DOPA for 21 days (Fig. 5A). During the chronic L-DOPA treatment, locomotion, including rotations and distance traveled in 30 min, was measured; LIDs shown by the mice were quantified as abnormal involuntary movement (AIM) scores (Fig.5A). To confirm the lesion functionally, the apomorphine-induced rotation test was performed in both lesioned WT and cPSAP^D1^ mice, and there was no difference between the two groups (Fig.5B). Contralateral rotations and distance traveled in the open field test have been used to assess the antiparkinsonian effects of drugs in a 6-OHDA-induced hemiparkinsonian model^23–25^. The contralateral rotational response to L-DOPA sensitizes upon repeated treatment^25^. Importantly, lesioned cPSAP^D1^ mice traveled more on the 14^th^ and 21^st^ day of L-DOPA treatment as compared with lesioned WT mice, and displayed significant sensitization (*p*_(slope)_<0.01); meanwhile, lesioned WT mice only showed a slight trend of sensitization (*p*_(slope)_=0.42) (Fig.5C). Consistently, lesioned cPSAP^D1^ mice rotated more at all time points of L-DOPA treatment as compared with lesioned WT mice and displayed significant sensitization (*p*_(slope)_<0.05); meanwhile, lesioned WT mice only showed a mild trend of sensitization (*p*_(slope)_=0.28) (Fig 5D). Furthermore, lesioned cPSAP^D1^ mice showed decreased dyskinesia score upon L-DOPA treatment, which is significant in the orolingual (OL) part (Fig. 5E), as compared to the lesioned WT mice. Lastly, to validate the lesion pathologically, we performed autoradiographic detection of dopamine transporter (DAT) on these mouse brain sections. We observed clear postmortem loss of DAT in both WT and cPSAP^D1^ mice (Fig. 5F).

**Figure 5.**
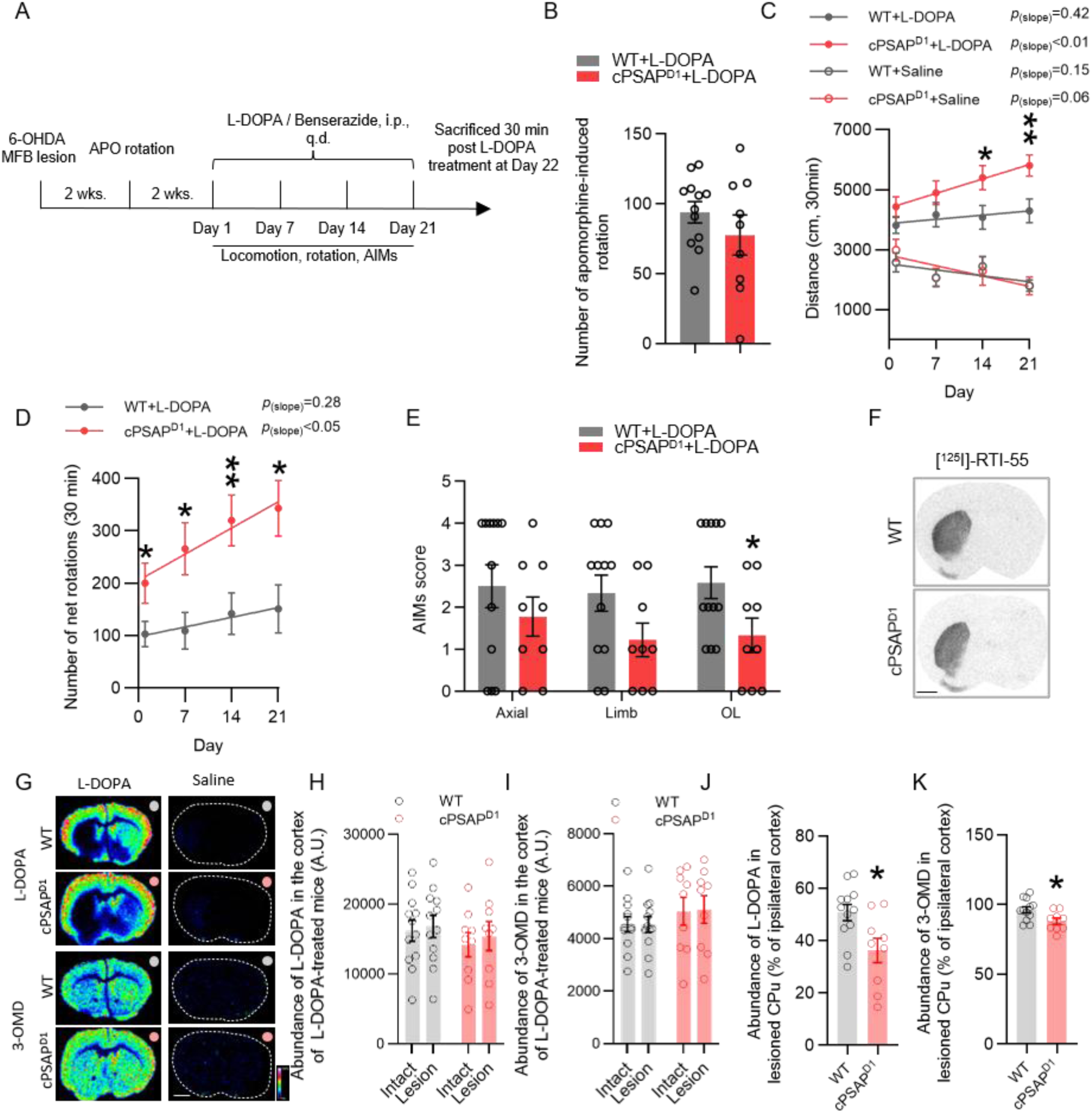
cPSAP^D1^ mice show increased locomotor sensitization to L-DOPA and less vulnerability to LID, accompanied by reduced accumulation of L-DOPA in the lesioned striatum. **(A)** Timeline of 6-OHDA MFB lesion, L-DOPA treatment, behavior recording, and sacrifice of studied mice. **(B)** Apomorphine-induced rotations (30 min) of WT and cPSAP^D1^ mice with 6-OHDA MFB lesion. **(C)** Distance traveled in the open field test (30 min) of lesioned WT and cPSAP^D1^ mice treated with L-DOPA or saline. **(D)** Net rotations (30 min, contralateral-ipsilateral) of WT and cPSAP^D1^ mice treated with L-DOPA. **(E)** Amplitude scores of AIMs at Day 21, including axial, limb, and orolingual (OL) parts, of WT and cPSAP^D1^ mice with MFB lesion and chronically treated with L-DOPA. **(F)** Representative autoradiograph showing DAT binding in the striatum of WT and cPSAP^D1^ mice. **(G)** Representative ion images of peaks of L-DOPA and its metabolite 3-OMD (3-O-methyldopa) in the cortex and striatum of WT and cPSAP^D1^ mice treated with L-DOPA or saline. The dots indicate the 6-OHDA-lesioned side. **(H-I)** Abundance of L-DOPA (H) and 3-OMD (I) in the cortex of L-DOPA-treated WT and cPSAP^D1^ mice. A.U., arbitrary units. (**J-K**) Abundance of L-DOPA (J) and 3-OMD (K) in the lesioned striatum of L-DOPA-treated WT and cPSAP^D1^ mice. Data are presented as mean ± S.E.M. N (WT+L-DOPA, cPSAP^D1^+L-DOPA, WT+Saline, cPSAP^D1^+Saline) = 12, 9, 8, 6. Student’s *t*-test. \**p* ˂ 0.05, \*\**p* ˂ 0.01 versus WT+L-DOPA. *p*_(slope)_, *p-value* of slope deviation from zero. Scale bar, 1mm.

We recently used MALDI-MSI to show that L-DOPA and its metabolite 3-O-methydopa (3-OMD) are abnormally elevated in various brain regions of LID primate^26^. To validate this finding in mice and investigate whether this mechanism plays a role in our study, we applied MALDI-MSI to map L-DOPA and 3-OMD at the striatal level of the studied mouse brains. Consistent with our previous study, L-DOPA accumulated throughout the brain, except in the intact striatum and white matter of L-DOPA-treated mice (Fig.5G). Likewise, 3-OMD accumulated in all brain regions, except in the white matter (Fig. 5G). In the cortex, L-DOPA and 3-OMD accumulation showed no difference between intact and lesion sides or genotypes (Fig. 5H-I). As L-DOPA was barely measurable in the intact striatum, to avoid technical variations among sections, we took the ipsilateral cortex as an internal reference for analysis of the lesioned striatum. Intriguingly, cPSAP^D1^ mice showed significantly less L-DOPA and 3-OMD accumulation in the lesioned striatum than WT mice (Fig. 5J-K).

### L-DOPA chronic treatment disturbs striatal lipid metabolism in hemi-parkinsonian WT mice, but not cPSAP^D1^ mice

To understand the reduced vulnerability of cPSAP^D1^ mice to LID from a lipid perspective, we performed spatial lipidomics using MALDI-FTICR-MSI with brain sections from these mice and quantified lipid levels specifically in the striatum of the intact and lesioned sides. With an untargeted analysis, 3875 peaks were captured, including 1964 peaks in negative ion mode and 1911 peaks in positive ion mode. Ratios of the peak area of the lesion side versus the intact side have been calculated in all mice. Multiple *t*-tests comparing ratios between the L-DOPA and saline treatment groups were performed separately in WT and cPSAP^D1^ mice (Fig. 6A, B). Interestingly, 48 peaks showed significant changes in WT mice, whereas no peaks displayed such changes in cPSAP^D1^ mice (Fig. 6A, B). Through further annotation, 12 out of those 48 peaks have been identified as lipid species (Fig. 6A). Specifically, 7 of these lipid species, including PE(40:7), PE(38:6), PE(36:4), PC(40:7), PI(38:5), PE-O(38:7), and PE-O(40:8), showed augmented levels in the lesioned striatum of WT mice treated with L-DOPA (Fig. 6A, C, D). Meanwhile, levels of CPA(18:1), LPE(18:3), PC(24:0), PHDdiA-PE, and S-7KPC in the lesioned striatum of WT mice treated with L-DOPA were reduced (Fig. 6A, C, E). By contrast, none of the 12 identified lipid species showed changes in the lesioned striatum of cPSAP^D1^ mice treated with L-DOPA, compared with the saline-treated group (Fig. 6B, D, E).

**Figure 6.**
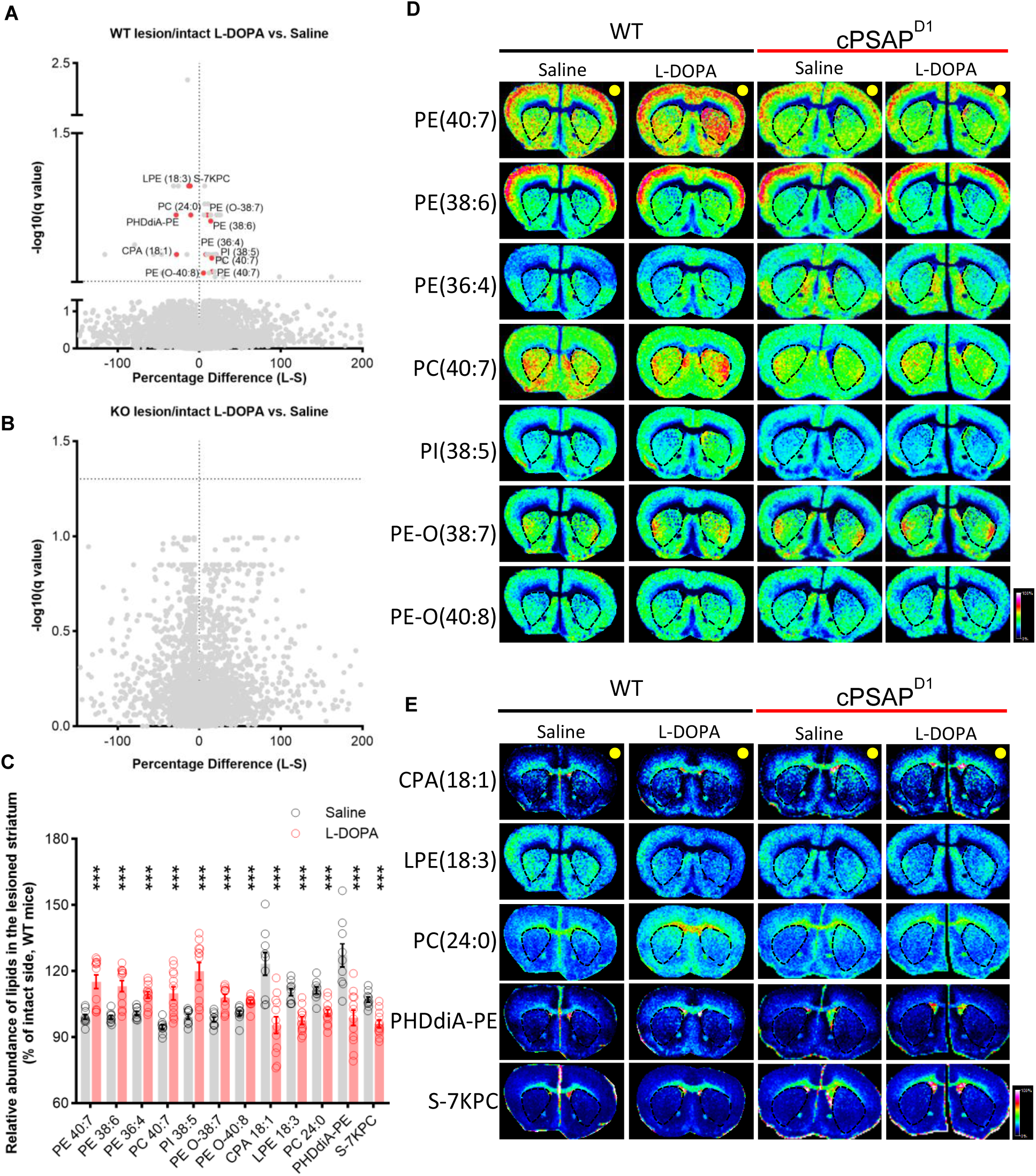
Hemiparkinsonian WT mice, but not cPSAP^D1^ mice, exhibit altered lipid metabolism in the lesioned striatum with chronic L-DOPA treatment. **(A)** Volcano plot showing ratio difference and the minus logarithm of q value (-log_10_(q value)) of peak area of peaks captured by MALDI-MSI in the striatum of hemiparkinsonian WT mice with chronic L-DOPA treatment; ratios of the peak area of the lesion side versus the intact side were calculated, and corrected multiple *t-*tests comparing these ratios between the L-DOPA (L) and saline (S) treatment groups were performed; the significantly changed peaks were annotated manually, and specific lipids were identified and labeled red in the plot. (**B**) Volcano plot showing peaks captured by MALDI-FTICR-MSI in the striatum of hemiparkinsonian cPSAP^D1^ mice with chronic L-DOPA treatment. (**C**) Graph showing significantly changed lipids in WT mice. N (WT+L-DOPA, cPSAP^D1^+L-DOPA, WT+Saline, cPSAP^D1^+Saline) = 12, 9, 8, 6. Student’s *t*-test; each circle represents one mouse. (**D**) Representative images of lipids that increased in the lesioned striatum of hemiparkinsonian WT mice, but not cPSAP^D1^ mice, chronically treated with L-DOPA, including PE(40:7), PE(38:6), PE(36:4), PC(40:7), PI(38:5), PE-O(38:7), and PE-O(40:8). (**E**) Representative images of lipids that decreased in the lesioned striatum of hemiparkinsonian WT mice, but not cPSAP^D1^ mice, chronically treated with L-DOPA, including CPA(18:1), LPE(18:3), PC(24:0), PHDdiA-PE, and S-7KPC. MALDI-FTICR-MS ion images are shown using a rainbow scale (scaled to 100% of the maximum ion intensity) for visualization.

## DISCUSSION

L-DOPA is the most frequently used dopamine replacement therapy for PD. However, while benefiting from motor symptom alleviation, many patients suffer from dyskinesia induced by chronic treatment with L-DOPA. In general, there are three types of dyskinesia, including peak-dose dyskinesia, diphasic dyskinesia, and off-period dystonia^7^. Physiologically, L-DOPA is transformed into DA by Dopa Decarboxylase (DDC) in the nigrostriatal dopaminergic terminals; with the progression of PD, the loss of dopaminergic innervation and reduction of dopamine transporters lead to insufficient storage of DA in the terminals, which causes increased concentration in the synaptic cleft when L-DOPA is taken. Consequently, D1 receptor signaling in the direct pathway is overstimulated, which may be the mechanism of peak-dose dyskinesia. Interestingly, D1 receptor density, but not D2 receptor density, is increased in the striatum of LID primates, implicating a more important role of D1 receptor in LID^27^. L-DOPA has a short half-life and causes pulsatile stimulation of dopamine receptors when coordinated storage and release of DA has been damaged due to loss of dopaminergic terminals^28^. However, the dopamine system alone does not explain all forms of LID, as many other systems such as serotonergic, glutamatergic, adenosine, GABAergic, adrenergic, opioid, and histaminergic systems have also been implicated in the mechanism of LID^3^. At the molecular level, widespread molecular adaptations in the dopamine-denervated striatum have been reported^1^. Additionally, oxidative stress and neuroinflammation underlie LID^16^. Therefore, an ideal LID therapy should target multiple systems by either interacting with multiple receptors, or modulating common intracellular signaling pathways of different system, or regulating shared downstream effector gene expression, as proposed elsewhere^3^.

Lipid metabolism dysregulation, including glycerophospholipids and sphingolipid metabolism, has been reported in LID in rats^9^ and non-human primates^10^. Sphingolipid-related alterations have been found in the cerebrospinal fluid and plasma from PD patients with LID^8^. Where these changes arise from and how they mediate the development of LID remain elusive. PSAP modulates neuronal sensitization to oxidative stress and regulates the metabolism of both glycerophospholipids and sphingolipids in neurons^14^. In the dopaminergic system, our previous work revealed an important and unique role of PSAP in lipid metabolism^13^. Therefore, it is also interesting to investigate if PSAP is responsible for the lipid changes in LID, especially sphingolipids and glycerophospholipids. To answer the question, we first examined the levels of PSAP in the striatum of a hemiparkinsonian PD rat model chronically treated with L-DOPA. Interestingly, an upregulation of PSAP transcription was found in the lesioned striatum of LID rats. Thus, PSAP might participate in the lipid profile changes in LID. However, why PSAP levels are increased in the striatum remains undetermined, though a response to the oxidative stress induced by L-DOPA administration might be a reason.

As the dopamine-denervated and overstimulated D1R-expressing medium spiny neurons (MSNs) have long been suspected to cause the emergence of LID^27^, the increased PSAP may be derived from D1R-MSNs. D1R neurons are distributed both in the striatum and non-striatal areas, including cortical layer 6, the claustrum, and the lateral septum. Consistently, PSAP was deleted in all these D1R-expressing regions. However, unaltered levels of striatal markers and neuropeptides, and the normal responsiveness to psychostimulants, including amphetamine and cocaine, suggest that PSAP deletion in D1R MSNs has few consequences on striatal neurons. The slightly increased dopamine-related neurotransmitters could reflect compensation by the dopaminergic system. To investigate if the lipid-related function of PSAP applies to D1R neurons, we applied MALDI-FTICR-MSI to profile the lipid landscape of brains from these mice. As expected, strong autofluorescence, probably generated by lipofuscin, was detected in these mice. However, although D1R neurons are mainly located in the striatum, when looking into the anatomical distribution of the autofluorescence, we found signals mainly in non-striatal areas. In accordance with the distribution of lipofuscin, MALDI-FTICR-MSI revealed a non-striatal distribution of lipid changes in cPSAP^D1^ mouse brains, particularly in the claustrum. In contrast, in the striatum, few lipid changes were detected. In detail, certain BMPs, gangliosides, PEs, PSs, PI, and CerP were elevated, while mainly sulfatides were reduced in the non-striatal regions. Interestingly, deficiency of progranulin (PGRN), another lysosomal protein that interacts with PSAP, reduces BMP levels in cells and tissues^29^. Our results suggest that PSAP plays different roles in striatal and non-striatal D1R-neurons. Lipid turnover in striatal and non-striatal D1R-neurons is divergent. Consistent with the lipid changes in the non-striatal area, we detected decreased levels of Oprk1 in the claustrum of cPSAP^D1^ mice. While looking into cortical function by measuring glutamate release, we observed impaired evoked glutamate release in the deep layer cortex. These results indicate that lipid changes in D1R neurons of the cortex and claustrum caused molecular and functional changes, the mechanism and behavioral consequences of which require further investigation. Therefore, depletion of PSAP has little detrimental influence on D1R neurons in the striatum, in terms of essential markers, responsiveness to psychostimulants, and lipid metabolism; on the contrary, non-striatal D1R neurons are largely affected.

PSAP transcription levels were found to be upregulated in the lesioned striatum of LID rats. Interestingly, cPSAP^D1^ mice were more sensitive to L-DOPA but less susceptible to LID, suggesting that PSAP regulates the responsiveness of striatal D1R neurons to L-DOPA treatment. We previously reported that L-DOPA levels are abnormally elevated in various brain regions of LID primates^26^; validating this finding, we found accumulated L-DOPA in the mouse brains we studied. The rate of L-DOPA metabolism in the intact striatum may be fast enough so that L-DOPA is not accumulated. Loss of PSAP in D1R neurons has either increased the turnover of L-DOPA or prevented accumulation in the lesioned striatum, which needs further investigation. Consistent with lipid metabolism dysregulation in LID rats and patients, certain glycerophospholipid species were altered in the lesioned striatum of WT LID mice. Interestingly, these lipid changes disappeared in cPSAP^D1^ LID mice. Therefore, the increased sensitization to L-DOPA and reduced susceptibility of cPSAP^D1^ mice to LID may be partially attributed to the prevention of L-DOPA-induced lipid changes by PSAP deletion in striatal D1R neurons. Although it has been reported that spontaneous locomotor activity and LID are not linked in 6-OHDA parkinsonian rats^25^, the mechanism underlying the divergent influence of PSAP on these two aspects remains to be further investigated. Due to the technical difficulties in achieving PSAP deletion only in striatal D1R neurons, the effect of PSAP deletion in non-striatal D1R neurons cannot be ruled out in counteracting LID. However, little evidence regarding the role of the claustrum, layer 6, and lateral septum in LID exists.

In conclusion, we identified upregulated PSAP levels in a LID model. PSAP genetic deletion in non-striatal D1R neurons causes changes in levels of cell markers and related functions, along with lipofuscin accumulation mainly composed of sphingolipids and glycerophospholipids and reduced sulfatides. By contrast, PSAP genetic deletion in striatal D1R neurons causes few changes in levels of dopaminergic markers, striatal markers, neuropeptides, and neurotransmitters, responses to psychostimulants, and lipid metabolism in the striatum. Mice with PSAP depletion in D1R neurons are more sensitive to L-DOPA treatment but less susceptible to LID, with reduced L-DOPA accumulation in the lesioned striatum, which may be partially attributed to preventing lipid changes induced by chronic L-DOPA treatment. Taken together, these results suggest that PSAP differentially modulates lipid metabolism in striatal and non-striatal D1R-expressing neurons and regulates L-DOPA responses and LID, offering a potential therapeutic target that benefits both aspects.

## MATERIALS AND METHODS

### Animals

Eight-week-old Sprague-Dawley male rats and ten- to twelve-month-old transgenic C57BL/6J mice (male and female) were housed in air-conditioned rooms (20°C/53% humidity) with ad libitum to food and water in 12-hour light/dark cycles. The transgenic C57BL/6J mice were obtained by crossing previously described conditional PSAP gene-targeted (exon 2-4) mice with mice expressing Cre under the promoter of the dopamine D1 receptor (D1R) (D1-Cre)^13^. Mice heterozygous for Cre (+/-) and homozygous for PSAP-floxed (+/+) were considered conditional knockout mice (cPSAP^D1^). Mice without Cre expression (-/-) and homozygous for PSAP-floxed (+/+) were used as wild-type (WT) controls. The D1-Cre mice (EY262) were previously described and provided by GENSAT^30^. All animal experiments were approved by the local ethical committee at Karolinska Institute (N1525-2017, N350/08, N105/16, and N3218-2022) and conducted according to the European Communities Council Directive of 24 November 1986 (86/609/EEC).

### Medial forebrain bundle (MFB) 6-OHDA lesion and L-DOPA treatment

Animals were anesthetized with isofluorane (3% for induction, 1% for maintenance) with 0.5 lpm airflow (mice) or 80/5 mg/kg ketamine/xylazine (i.p.; Parke-Davis/Bayer), pretreated with 25/5 mg/kg desipramine and pargyline (i.p.; Sigma-Aldrich) half an hour before surgery. Under anesthesia, animals were mounted on a stereotaxic frame (Kopf) with thermal support, with their heads fixed and aligned horizontally and vertically to the frame. We applied eye lubricant to protect the eyes from drying. Local skin anesthesia was achieved by applying lidocaine. The coordinates were anterior-posterior: −2.8 mm, medial-lateral: −2.0 mm, and dorsal-ventral: −9.0 mm for rats, and anterior-posterior: −1.1 mm, medial-lateral: −1.1 mm, and dorsal-ventral: −4.8 mm for mice, referring to bregma and the dural surface according to the stereotaxic atlas^31^. Two weeks after MFB lesion, we validated the lesion by the apomorphine-induced rotation test (1mg/kg, i.p.; Sigma-Aldrich). Four weeks after MFB lesion, we treated mice with L-DOPA or saline (i.p.) daily for 21 days. For rats, we administered 10/7.5 mg/kg L-DOPA/benserazide (Sigma-Aldrich). For mice, we injected 3 and 6 mg/kg to induce stable levels of AIMs during the first two weeks, and 6 mg/kg to maintain AIMs during the third week.

### Autoradiographic detection of dopamine transporter (DAT)

Fresh mouse brains were frozen in isopentane placed on dry ice, immediately after the dissection, and stored at −80°C. Fresh frozen brains were embedded in OCT and sliced (12μm) with a cryostat (Leica CM 3050S). Fresh-frozen sections mounted on Superfrost slides were used for autoradiographic detection of DAT. Sections were pre-incubated in binding buffer (50 mM Tris–HCl/120 mM NaCl, pH 7.5) for 20 min, followed by incubation in binding buffer with 50 pM [125I] RTI-55 (Perkin-Elmer Life Sciences) and 1 μM fluoxetine (Tocris Bioscience) for 60 min. To define non-specific binding, 100 μM nomifensine (Sigma-Aldrich) was added to the assay. Finally, sections were washed in ice-cold binding buffer for 10 s twice, then quickly dipped in deionized water. Sections were dried in a hood and then exposed to Kodak Biomax MR Film (Sigma-Aldrich) in a dark room. After two days, the film was developed, and autoradiograms were digitized with a high-resolution scanner (Epson Perfection V750 PRO). Optical densitometry was performed with ImageJ.

### Locomotion, rotation, and abnormal involuntary movements (AIMs)

To measure locomotion and rotations of the mice treated with L-DOPA or saline, mice were placed in a 30×30 cm arena immediately after the injection and tracked with a ceiling camera. All mice were recorded for 30 min on day 1, 7, 14, and 21 of the chronic treatment. Number of rotations and distance travelled were automatically quantified by using EthoVision XT11.5 software (Noldus). Right after the tracking in the arena, the mice were transferred gently to transparent cylinders with a 20 cm diameter and video recorded with a camera from the frontal side. The mice were recorded for 5 min, during which the AIMs were analyzed. For AIM scoring, an established scale for rodents was used. Briefly, AIMs were categorized as three types: axial, limb, and orolingual (OL). The amplitude of each AIM subtype was assessed on a 1-4 point scale. Basic AIMs (time-based) were not included in the analysis.

### Open field test with psychostimulants

Mice were subjected to the open field test immediately after receiving amphetamine (3mg/kg) or cocaine (20mg/kg) treatment (i.p.). The test was conducted in a 46 × 46 cm arena with a 30-lux indirect light. Mice were allowed to move freely in the arena for 30 min and video recorded by a ceiling camera. EthoVision XT11.5 (Noldus) software was used for video tracking. Total distance traveled in the arena was quantified automatically by the software.

### Glutamate release by FAST

WT or cPSAP^D1^ mice were anesthetized with isoflurane (3% for induction, 0.7–1% for maintenance) and mounted in a stereotaxic frame (David Kopf Instruments) fitted with a Cunningham mouse adapter (Stoelting Co.). Cranial windows were drilled over the cortex (AP: +1.0mm; ML: ±1.5mm; DV: −1.5mm versus bregma), and microelectrode arrays (MEAs) were inserted into deep layer cortex. As previously described^32^, glutamate dynamics were assessed on a subsecond timescale by MEA recordings with two of four electrode sites coated with L-glutamate oxidase enzyme, which breaks down L-glutamate into α-ketoglutarate and peroxide (H_2_O_2_). By using constant-voltage amperometry with the application of a fixed potential, the H_2_O_2_ was oxidized, with electron loss, and the resulting current was recorded using a Fast Analytical Sensing Technology-16 (FAST-16 MKII) electrochemistry instrument (Quanteon). Depolarization-induced glutamate release was induced by an isotonic solution of 70 mM KCl ejected for 1 s at 1 min intervals through a glass micropipette positioned at a distance of 50–100 μm from the MEA recording sites. For exogenously applied glutamate, 30 μM of glutamate was applied in the same way. A MATLAB graphic interface was used to calculate concentrations of glutamate from an average of 3–5 amplitudes per mouse. The area under the curve (AUC) of the glutamate waveform, maximum amplitude of evoked glutamate (Evoked Glu, excluding amplitudes less than 0.5 μM), and the decay time from maximum amplitude to 80% decay (T80) were measured. The tonic glutamate levels were determined as the current recorded on the sentinel sites subtracted from the current on the glutamate recording sites^33^.

### Fluorescent in situ hybridization (FISH)

FISH was conducted on fresh-frozen sections with an RNAscope Fluorescent Multiplex Assay (Advanced Cell Diagnostics). On the day of the experiment, fresh-frozen sections were first fixed with 4% PFA in 1×PBS-DEPC for 15 min at 4°C. After washing in 1×PBS, sections were dehydrated in graded ethanol (70%, 80%, 95%, and 100%), followed by incubation with protease Ⅳ for 30 min at room temperature. Upon washing in 1×PBS-DEPC, sections were hybridized with PSAP probe (Mm-Psap-O1, cat. 529201), D1R probe (Mm-D1-C3, 461901-C3), PDYN probe (Mm-Pdyn-C3, 318771-C3), or PENK probe (Mm-Penk-C2, 318761-C2) for 2h at 40 ° C. Upon probe incubation, four amplification steps (AMP-1FL, 30 min; AMP-2FL, 15 min; AMP-3FL, 30 min; AMP-4FL, 15 min) were applied at 40°C. Lastly, sections were counterstained with DAPI and covered with coverslips using fluorescent mounting medium (#S3023, Dako). Fluorescent images were acquired with a Carl Zeiss LSM 880 confocal microscope; tile scanning was applied to obtain a whole view of the striatum. Mean fluorescence intensity was measured using ImageJ.

### Radioactive in situ hybridization (ISH)

^35^S-labeled antisense cRNA probes against Gnb4, Ntng2, Oprk1, Slc17a6, Sstr2, or Psap were prepared by *in vitro* transcription from a cDNA clone corresponding to fragments of Gnb4, Ntng2, Oprk1, Slc17a6, Sstr2, or Psap, respectively. The transcription was conducted with 100 ng of linearized plasmid using ^35^S-UTP (1000 Ci/mmol) and T3 RNA polymerase. ISH was carried out as previously described^34^. Briefly, 12μm thick fresh frozen sections were fixed with 4% PFA for 5 min at room temperature. Upon fixation, sections were washed in 4 × sodium chloride–sodium citrate buffer (SSC) for two times, followed by 10 min incubation in 0.25% acetic anhydride in 0.1 M triethanolamine/4 × SSC (pH 8) at room temperature. Afterwards, sections were dehydrated in graded alcohols and hybridized in 50μl of hybridization solution (20 mM Tris–HCl/1 mM EDTA/300 mM NaCl/50% formamide/10% dextran sulfate/1 × Denhardt’s/250 μg/ml yeast tRNA/100 μg/ml salmon sperm DNA/0.1% SDS/0.1% sodium thiosulphate) containing ^35^S-labeled Gnb4, Ntng2, Oprk1, Slc17a6, Sstr2, or Psap probe, overnight, at 55°C. The second day, sections were washed in 4 × SSC (5 min, four times), incubated in RNAse A (20 μg/ml) (20 min, at 37°C), then sequentially washed in 2 × SSC (5 min, twice), 1 × SSC (5 min), 0.5 × SSC (5 min, twice) at room temperature, and rinsed in 0.1 × SSC at 65°C (30 min, twice) (all washing buffer contained 1 mM DTT). After the last washing in 0.1 × SSC at room temperature, the sections were dehydrated in graded ethanol. In the end, sections were exposed on X-ray films for 1-2 weeks. Autoradiograms were acquired with a Dia-Scanner (Epson Perfection 4870 PHOTO). Optical density values (arbitrary unit) were measured in the claustrum using Image J, subtracting background signal.

### Immunofluorescence and lipofuscin formation autofluorescence

Mouse brains were perfused with PBS, followed by 4% PFA. After dissection, mouse brains were post-fixed in 4% PFA for 24 h, then dehydrated in 30% sucrose until the tissue sank. Processed brains were sliced (30 μm) with a cryostat (Leica CM 3050S). Free-floating sections were stored in antifreeze solution at −20°C. On the day of the experiment, free-floating sections were washed in PBS for 5 min, three times, then incubated in blocking buffer (5% normal donkey serum, 0.25% Triton-X in PBS) for 1 h at room temperature. Then, primary antibodies were applied, including rat anti-D1R (1:100, #D2944, Sigma-Aldrich), chicken anti-TH (1:500, ab76442, Abcam), mouse anti-DARPP32 (1:100, #2302, Cell signalling technology). The following day, sections were washed in PBS for 5 min, three times, and incubated for 1h at room temperature with corresponding fluorophore-conjugated secondary antibodies: donkey anti-rat IgG Alexa Fluor 647 (1:500; #712-605-153, Jackson ImmunoResearch), goat anti-chicken IgY Alexa Fluor 405 (1:500; #ab175674, Abcam), donkey anti-mouse IgG Alexa Fluor 488 (1:500; #A-21202, Thermofisher Scientific). After washing in PBS, sections were mounted on microscopic slides and covered with coverslips using fluorescent mounting medium (S3023, Dako). Fluorescent images were acquired with a Carl Zeiss LSM 880 confocal microscope; tile scanning was applied to obtain a whole view of the striatum. Mean fluorescence intensity (MFI) was measured using ImageJ. For lipofuscin imaging, fixed mouse brain sections were imaged directly with a Carl Zeiss LSM 880 confocal microscope in the 594-channel. MFI was measured in the same way as aforementioned.

### MALDI-FTICR-MSI analysis of lipids

Fresh frozen mouse brains were cut at a thickness of 12 μm using a cryostat microtome (Leica CM, Leica Microsystems). Tissue sections were thaw-mounted onto conductive indium tin oxide (ITO) glass slides (Bruker Daltonics) and stored at −80 °C. Sections were desiccated at room temperature for 15 min before spray coating of norharmane matrix solution. Prior to matrix coating, the slide was scanned on a flatbed scanner (Epson Perfection V500). The matrix solutions were prepared by dissolving the norharmane matrix powder in 80% MeOH (7.5 mg/ml) solution in a glass vial and sonicated briefly. An automated pneumatic sprayer (HTX-Technologies LLC, Chapel Hill, NC, USA) was used, which was combined with a pump (AKTA FPLC P-905 pump, Cytiva, Uppsala, Sweden) to spray heated matrix solution over the tissue sections. The pump was kept running at 100 μL/min using a 50% acetonitrile pushing solvent before the experiments to ensure a stable flow of the solvent with isocratic pressure. The matrix solution was sprayed using instrumental parameters of a solvent flow rate of 70 μL/min at isocratic pressure, a nitrogen flow of 6 psi, spray temperature of 60 °C, 15 passes (all horizontal), a nozzle head velocity of 1200 mm/min, and track spacing of 2.0 mm.

All MALDI-MSI experiments for lipid imaging were performed in both negative and positive ionization modes on the same tissue sections using a MALDI-FTICR (Solarix XR 7T-2ω, Bruker Daltonics) mass spectrometer equipped with a Smartbeam II 2 kHz laser. The size of laser was chosen to give a lateral resolution of 100 μm in both polarities with an offset value of 50 μm to ensure no laser ablation overlaps between the polarity switch of the analysis. The instrument was tuned for optimal detection of lipid molecules (*m/z* 200−2000) in both polarities using the quadrature phase detection (QPD) (2ω) mode. The time-of-flight (TOF) values were set at 0.8 ms for positive and 1.0 ms for negative ion mode analysis and the transfer optics frequency was kept at 4 MHz for both polarity analyses. The quadrupole isolation *m/z* value (Q1 mass) was set at *m/z* 220.00 for both polarity analysis. Spectra were collected by summing 100 laser shots per pixel in both polarities. Both methods were calibrated externally with red phosphorus over an appropriate mass range. Ion signals of m/z 885.549853 (monoisotopic peak of [PI(38:4)-H]^-^) and *m/z* 798.540963 (monoisotopic peak of [PC(34:1)+H]^+^) were used for internal calibration for negative and positive polarity analysis, respectively. The laser power was optimized at the start of each analysis and then held constant during the MALDI-MSI experiment. Any possible bias due to factors such as matrix degradation or variation in mass spectrometer response was minimized by randomized analysis of the tissue sections.

Identification of lipids was performed in a similar way as we previously reported on mouse brain tissue sections^13^. Briefly, the lipid ions were primarily identified by database searches (LIPID MAPS, Nature Lipidomics Gateway, www.lipidmaps.org) based on the high mass accuracy provided by the Fourier-transform ion cyclotron resonance (FTICR)-MS analysis. After the MALDI-MSI experiments, MALDI-tandem MS (MS/MS) was performed on tissues by collecting spectra from the brain regions where the target ion is abundant using MALDI-(collision-induced dissociation) CID-FTICR, and the product ions were compared to product ion spectra of standards obtained from the LIPID MAPS database (Nature Lipidomics Gateway, www.lipidmaps.org) and/or previously published data from the literature.^13^ In the case of MALDI-MS/MS analysis, freshly prepared matrix-coated brain tissue samples were imaged at 100 μm resolution for the target ions, and brain tissue distributions of the product ions were compared to the distribution of the precursor ion. In the case of sodium, potassium, and matrix adducts of the same lipid species, brain tissue distributions of the adduct ions were compared to the [M+H] + ions. Please see supplementary information Table S1 for a detailed explanations of lipid identification.

Image analysis: MSI data were visualized in FlexImaging (v.5.0, Bruker Daltonics). For further analysis, data were imported into SCiLS Lab (v.2019a Pro, Bruker Daltonics), and brain regions were annotated according to Paxinos and Franklin’s stereotaxic atlas^31^. All individual spectra were normalized to the root-mean-square (RMS) of all data points. The average peak areas of the list of annotated lipid species from each brain region in the mass range *m/z* 400−2000 were exported in both polarities (Supplementary Information) from SCiLS for statistical analysis.

### MALDI-FTICR-MSI analysis of neurotransmitters and neuropeptides

For neurotransmitter and metabolite analysis, a previously described protocol for MALDI-MSI was used with minor modifications.^35^ Fresh-frozen mouse brains were cut at a thickness of 12 µm using a cryostat microtome (Leica CM, Leica Microsystems). Tissue sections were thaw-mounted onto conductive indium tin oxide (ITO) glass slides (Bruker Daltonics), and stored at −80°C. To minimize enzymatic degradation, sections were thawed and dried in a vacuum desiccator for 20 min. Reactive matrix, FMP-10, was dissolved in 5.5 ml of 70% acetonitrile (4.4 mM) and sprayed over the tissues using an automated pneumatic sprayer (TM-Sprayer, HTX Technologies). The nozzle temperature of the sprayer was set at 90 °C, and the reagent was sprayed pneumatically (6 psi of N2) onto the sample in twenty horizontal passes at a linear nozzle velocity of 110 cm/min with 2 mm track spacing and a flow rate of 80 μl/min. Prior to MSI analysis, the slide was scanned on a flatbed scanner (Epson perfection V500). All MALDI-MSI and experiments were performed in positive ionization mode using a MALDI-FTICR (solariX 7T 2ω, Bruker Daltonics) mass spectrometer equipped with a Smartbeam II 2 kHz laser. Data were acquired within the range of *m/z* 150-1000 by firing 100 laser shots per raster position and Q1 mass was set to *m/z* 379. The lateral resolution was 100 µm. The method was externally calibrated using red phosphorus and internally calibrated using the FMP-10 cluster ion signal (*m/z* 555.2231) as lock mass. Identification of neurotransmitters and metabolites has been described elsewhere. All chemicals and solvents were purchased from Sigma-Aldrich and were used without further purification. Reactive matrix for detection of neurotransmitters (FMP-10) was purchased from Tag-ON AB (Uppsala, Sweden). For neuropeptides, we used a slightly modified tissue-washing protocol which involves the chloroform wash and proved to be the most effective method for the detection of endogenous neuropeptides and that was essential for reducing lipid-related signal suppression and improving the signal-to-noise ratio for neuropeptides.^36^ Briefly, the slides were dried with a stream of nitrogen followed by vacuum desiccation for 20 min. The washing procedure was performed by fully immersing the glass slide with the tissue sections in a glass Petri dish containing 45 mL of chloroform for 35 s, with gentle swirling and continual movement of the slide in the chloroform throughout the wash. The chloroform was changed between washing each slide. After the washing, the slide was immediately placed in a vacuum desiccator and dried for 15 min before MALDI matrix 2,5-dihydroxybenzoic acid (DHB) at a concentration of 25 mg/mL in 50% ACN/0.2% trifluoroacetic acid (v/v) application. The DHB matrix solution was sprayed over the tissues using the automated sprayer (TM-Sprayer, HTX Technologies), with the following conditions: the nozzle temperature was set at 85°C, with a nitrogen gas pressure of 6 psi, a flow rate of 120 μL/min, a nozzle velocity of 1200 mm/min with four passes, and 2 mm track spacing. The laser power was optimized at the start of each run and then held constant during the experiment. The data were acquired in the mass range of *m/z* 450–3000 using for neuropeptides. The ion transfer optics parameters were set as follows: funnel RF amplitude 120.0 Vpp, RF amplitude TOF 350.0 Vpp, TOF 1 ms, and RF frequency transfer optic 4 MHz. The Q1 mass was set to *m/z* 650 for analysis of neuropeptides. The MS method was calibrated externally using red phosphorus and internally using the [PC (34:1)+K]^+^ molecular ion (*m/z* 798.54096) as the lock mass for analysis of neuropeptides. Tissue sections were analyzed in a random order to prevent any possible bias due to matrix degradation or variation in mass spectrometer sensitivity.

### Statistics

All statistical analyses were performed using Prism 9.3.1 (GraphPad). Student’s *t-test* was applied for two-group comparisons. One-way analysis of variance (ANOVA) followed by Bonferroni’s *post hoc* test was used for multiple-group comparisons. Two-way ANOVA followed by Bonferroni’s *post hoc* test was used for multiple-group comparisons with two independent factors. For matched data, repeated measures (RM) two-way ANOVA followed by Bonferroni’s *post hoc* test was used, assuming sphericity. Multiple *t*-tests were done in the volcano plots with a false discovery rate (FDR) set at 5% using the two-stage step-up method of Benjamini, Krieger, and Yekutieli. Data are presented as mean ± S.E.M. Sample sizes are detailed in each figure legend. *P*-value less than 0.05 was considered significant. *p<0.05, **p<0.01.

## ACKNOWLEDGMENTS

This work was supported by a Wallenberg Clinical Scholarship, Promobilia, Swedish Research Council, grants 2018-05501, 2019-01422, 2021-03293 and 2022-04198, the Swedish Brain Foundation, grants FO2023-0241 and FO2025-0323-HK-250, the Swedish Parkinson Foundation, the Science for Life Laboratory, the National Natural Science Foundation of China (No. 82401494), Strategic investment grant from the Department of Pharmaceutical Biosciences at Uppsala University (to I. K. No. 45230040), Lars Hierta Memorial Foundation grant (to I.K. No. FO2025-0296), the Jeansson Foundations grant (to I.K. No. J2025-0109), and the Royal Swedish Academy of Sciences grant (to I.K. No. ME2025-0115).

## AUTHOR CONTRIBUTIONS

Study conceptualization and design: P.S., Y.H., X.Z. Data collection and analysis: Y.H., I.K., Y.Y., A.N., R.S., I.M., and X.Z. Supervision: P.S, P.E.A, and X.Z. Y.H., I,K drafted and wrote the manuscript. All authors participated in the revision of the manuscript and approved the final version.

---

**Table S1.** List of assigned lipid species with high mass accuracy obtained from the MALDI-FTICR-MSI experiments. A search of the *m/z* values with a 0.01 *m/z* mass tolerance was conducted in LIPID MAPS for both negative and positive polarities, and included all the relevant ion types. Lipid species marked with two asterisks (**) were identified using mass accuracy, MS/MS and/or by comparing the observed distributions of different adducts of the same molecule across the coronal rat brain tissue sections. Lipids that are marked with one asterisk (*) were identified based solely on mass accuracy unless otherwise stated, as the peak intensity was too low for MS/MS analysis of the tissue. SHexCer species marked with one asterisk (*) were identified solely based on the *m/z* 241.0021 product ion (loss of water from the sulfated hexose head group); the SHexCer species without an asterisk were identified solely based on mass accuracy. PC species marked with one asterisk (*) were identified solely based on the *m/z* 184.073 product ion (phosphocholine head group). The fragments of BMP and PG are identical as two lipids are isomers. However, further differentiation between BMP and PG was made based on literature based on indicating that 90% of PG species are PG(34:1), while the most abundant BMP species is polyunsaturated fatty acid (PUFA)-containing PG(44:12) in the mouse brain (50 to 70%).^37^ The total BMP and the total PG in the brain is of the same magnitude.^37^ Therefore, we believe that the accumulations at *m/z* 865.50301 and *m/z* 841.50273 comes from PUFA-containing BMP(44:12) and BMP(42:10), respectively. Further, accumulations of BMP species in cPSAP^D1^ mice are in line with the accumulations of ganglioside species in the same brain regions (See Figure 3) which indicates lysosomal dysfunction in cPSAP^D1^. Moreover, BMP is primarily enriched in endosomal/lysosomal membranes and elevated BMP levels have been found in many lysosomal storage diseases^38^, which further hints that the accumulations at *m/z* 865.50301 and *m/z* 841.50273 comes from PUFA-containing BMP(44:12) and BMP(42:10), respectively.

| **Lipid Species Assignment** | **Ion Type** | **Formula** | **m/z theoretical** | **m/z observed** | **ppm error** |
|---|---|---|---|---|---|
| CerP(36:1)* | [M-H]<sup>-</sup> | C36H72NO6P | 644.50245 | 644.50244 | 0.0 |
| PE(36:4)** | [M-H]<sup>-</sup> | C41H74NO8P | 738.507929 | 738.50748 | -0.6 |
| PS 34:1** | [M-H]<sup>-</sup> | C40H76NO10P | 760.513408 | 760.51375 | 0.4 |
| PE(38:6)_2nd** | [M-H]<sup>-</sup> | C43H74NO8P | 763.511292 | 763.51173 | 0.6 |
| PS(36:2)_2nd** | [M-H]<sup>-</sup> | C42H78NO10P | 787.532426 | 787.53164 | -1.0 |
| PS(40:6)** | [M-H]<sup>-</sup> | C46H78NO10P | 834.529058 | 834.52917 | 0.1 |
| PS 40:4** | [M-H]<sup>-</sup> | C46H82NO10P | 838.560358 | 838.55949 | -1.0 |
| BMP(42:10)* | [M-H]<sup>-</sup> | C48H75O10P | 841.502509 | 841.50273 | 0.3 |
| SHexCer (t38:1) | [M-H]<sup>-</sup> | C44H85NO12S | 850.571972 | 850.5716 | -0.4 |
| PI 36:4_3rd** | [M-H]<sup>-</sup> | C45H79O13P | 859.524923 | 859.52435 | -0.7 |
| SHexCer(d40:2)_2nd* | [M-H]<sup>-</sup> | C46H87NO11S | 861.59602 | 861.59595 | -0.1 |
| BMP(44:12)* | [M-H]<sup>-</sup> | C50H75O10P | 865.502509 | 865.50301 | 0.6 |
| SHexCer(d41:2)* | [M-H]<sup>-</sup> | C47H89NO11S | 874.608357 | 874.60758 | -0.9 |
| SHexCer(d42:2)** | [M-H]<sup>-</sup> | C48H91NO11S | 888.624007 | 888.62236 | -1.9 |
| SHexCer(t42:2)** | [M-H]<sup>-</sup> | C48H91NO12S | 904.618922 | 904.62003 | 1.2 |
| SHexCer(t42:1)** | [M-H]<sup>-</sup> | C48H93NO12S | 906.634572 | 906.6346 | 0.0 |
| SHexCer(d44:2)** | [M-H]<sup>-</sup> | C50H95NO11S | 916.655308 | 916.65516 | -0.2 |
| SHexCer(t44:2)** | [M-H]<sup>-</sup> | C50H95NO12S | 932.650222 | 932.64943 | -0.8 |
| GM3(36:1)** | [M-H]<sup>-</sup> | C59H108N2O21 | 1179.737182 | 1179.73666 | -0.4 |
| GM2(36:1)** | [M-H]<sup>-</sup> | C67H121N3O26 | 1382.816555 | 1382.81556 | -0.7 |
| GM1(36:1)** | [M-H]<sup>-</sup> | C73H131N3O31 | 1544.869378 | 1544.86676 | -1.7 |
| PI (38:6)** | [M-H]<sup>-</sup> | C47H79O13P | 881.518553 | 881.5199 | 1.5 |
| CPA 18:1* | [M+Formate]<sup>-</sup> | C21H39O6P | 463.246629 | 463.2472 | 1.2 |
| LPE 18:3* | [M+OAc]<sup>-</sup> | C23H42NO7P | 534.283743 | 534.2843 | 1.0 |
| PHDdiA-PE* | [M-H]<sup>-</sup> | C33H62NO11P | 678.398772 | 678.3988 | 0.0 |
| PE 36:4** | [M-H]<sup>-</sup> | C41H74NO8P | 738.507929 | 738.5081 | 0.2 |
| PE O-38:7** | [M-H]<sup>-</sup> | C43H74NO7P | 746.513014 | 746.5136 | 0.8 |
| PE 38:6** | [M-H]<sup>-</sup> | C43H74NO8P | 762.507929 | 762.5079 | 0.0 |
| PE O-40:8** | [M-H]<sup>-</sup> | C45H76NO7P | 772.528664 | 772.5289 | 0.3 |
| PE 40:7** | [M-H]<sup>-</sup> | C45H76NO8P | 788.523579 | 788.5246 | 1.3 |
| PI 38:5** | [M-H]<sup>-</sup> | C47H81O13P | 883.534203 | 883.5333 | -1.0 |
| PC 24:0* | [M+H]<sup>+</sup> | C32H64NO8P | 622.444231 | 622.4451 | 1.4 |
| S-7KPC* | [M+H]<sup>+</sup> | C33H64O9NP | 650.439146 | 650.4403 | 1.8 |
| PC 40:7** | [M+H]<sup>+</sup> | C48H82NO8P | 832.585082 | 832.5832 | -2.3 |

